# Patient-Specific Acetabular Anatomy Defines an Admissible Cup-Placement Region and Geometric Trade-Offs in Total Hip Arthroplasty

**DOI:** 10.64898/2026.12.08.772344

**Authors:** Xuzheng Han, Huizhou Yang, Clarisse M. Zigan, Asim Rajpura, Tim N. Board, Casey A. Myers, Chadd W. Clary

## Abstract

Arthroplasty surgeons commonly attempt to restore the patient’s native center of rotation after total hip arthroplasty, but cup placement can be limited by bony constraints, cup coverage, excessive cup exposure, or limiting the bone removed during reaming. Based on these factors, a patient’s acetabular anatomy constrains placement of the cup within a range of feasible positions rather than to a single idealized target. This study developed and evaluated a patient-specific framework to identify acceptable cup positions and quantified trade-offs in cup center restoration, bony coverage, cup exposure, and bone volume removal between different placement strategies employed by surgeons. The implantation algorithm generated a cohort of all feasible candidate cup positions. Cup alignments were considered valid options when >90% of the upper cup surface lay within the acetabular rim and >70% of the cup fixation surface was in contact with acetabular bone. An optimal cup alignment was identified as the valid cup position causing the smallest change to the native acetabular center. For comparison purposes, two alternative placement strategies were simulated: perfect restoration of the native acetabular center and alignment to the teardrop. The algorithm was initially verified against a cohort of twenty-four cadaveric hips that underwent total hip arthroplasty with preoperative computed tomography and postoperative optical scanning to determine implant alignment. Subsequently, the algorithm was applied to a larger cohort of 200 native hips. In the experimental cohort, median center distance from the implanted cup was 2.60 mm for best-fit, 3.40 mm for native-COR, and 5.85 mm for teardrop placement. Best-fit and implanted placements did not differ in coverage or bone removal. Root mean square distances between the closest valid virtual position and the experimentally implanted cup was 1.43 ± 0.17 mm. In the larger cohort, the native acetabular center was among the valid virtual cup positions in 183 of 200 hips (91.5%). Referencing the teardrop provided the greatest coverage (95.56%, [90.86%, 99.53%]) and least exposed cup along the anterior margin, but required the greatest bone removal (15.95, [13.21, 19.81]cm³). Rim and fossa-floor positions were associated with coverage, bone removal, and anterior prominence, whereas native version and depth were associated primarily with prominence. Mapping the anatomically admissible region may support comparison of feasible reconstructions before final placement. Statement of Clinical Significance: Patient-specific cup-center maps may help balance hip-center restoration, host-bone coverage, bone preservation, and anterior containment during planning.

## 1. Introduction

Accurate acetabular component placement is crucial to successful total hip arthroplasty (THA). Malposition can contribute to instability [1], iliopsoas impingement [2], and polyethylene wear [3]. Although the Lewinnek safe zone of 40° ± 10° inclination and 15° ± 10° anteversion remains widely used as a reference [1], many dislocated THAs fall within these limits [4]. The functional orientation of an implanted cup also changes as the pelvis rotates between seated and standing positions. Abnormal spinopelvic motion can place an otherwise acceptable cup orientation in an unfavorable functional position and increase the risk of instability [5,6]. Patient-specific targets that account for spinopelvic mechanics have therefore been proposed [7]. Computed tomography (CT)-based three-dimensional (3D) planning allows cup size, position, and orientation to be evaluated together in relation to native anatomy [8]. Previous studies have found greater accuracy with 3D planning than with conventional two-dimensional templating for component sizing and reconstruction [9,10]. Direct comparisons have also shown less planned center-of-rotation (COR) medialization and smaller vertical COR error with 3D planning [11]. Automated methods have since incorporated statistical pelvis–cup relationships and residual bone thickness to guide cup size and position [12]. These approaches improve the consistency of a planned solution, but generally return a single preferred pose.

Cup translation (e.g., medialization, superiorization, etc.) changes geometric relationships that are not captured by cup orientations measured in frontal plane radiographs. Host-bone coverage is three-dimensional, and projected two-dimensional measures may overestimate or incompletely represent true 3D coverage [13,14]. Shifting the cup position to increase bony containment also shifts the COR and results in increased bone removal. Overhang of the cup along the anterior border of the acetabulum presents a separate concern as cup overhang has been associated with iliopsoas impingement [2]. The balance between cup coverage, cup overhang, bone removal, and restoration of the center of rotation varies with acetabular morphology. The native acetabular orientation, depth, and rim geometry differ substantially across the population [15], and a hemispherical cup does not always reproduce the asymmetry of the native rim [16,17].

Some recent computational studies have considered ranges of acceptable cup alignments rather than a single deterministic position. Feng et al. assessed bone coverage and impingement-free range of motion across cup positions in one normal hip model and two dysplastic hip models, but did not compare planned positions with surgically achieved placement [18]. Hsu et al. derived patient-specific target zones of impingement-free cup and stem orientations, but did not consider translational cup position or host-bone coverage [19]. Our previous femoral work similarly showed that patient and implant geometry can define a range of achievable stem positions rather than a single deterministic position [20]. It remains unclear how variation in patients’ native acetabular anatomy limit cup placement options and how surgeon alignment strategies change coverage, bone removal, and anterior cup exposure across the population.

The objectives of this study were to (1) develop an anatomy-based framework for defining a range of valid patient-specific cup alignments and compare the predicted range to experimentally implanted cup placements; (2) assess how alternative strategies for placing the acetabular cup influence acetabular center restoration, cup coverage, cup exposure, and bone volume removal; and (3) determine how native acetabular morphology affects the ability to restore the native hip center in a large cohort of specimens. We hypothesized that the native acetabular anatomy would define a restricted region of valid cup positions that does not always include the native acetabular center. We further hypothesized that the geometry of the acetabular rim and the depth of the fossa relative to the native center of the acetabulum would be associated with the amount of cup coverage, bone removal, and anterior cup overhang after THA.

## 2. Methods

### 2.1 CT-Based Cup-Placement Algorithm

Pelvic models were aligned to an anterior pelvic coordinate system defined by the bilateral anterior superior iliac spines and pubic landmarks (Fig. 1a). The anteroposterior (AP) axis was normal to the plane through the anterior superior iliac spines and mid-pubis and was directed anteriorly. The native hip center was used as the origin. Positive mediolateral (ML), AP, and superoinferior (SI) coordinates represented lateral, anterior, and superior displacement, respectively.

**Fig. 1.**
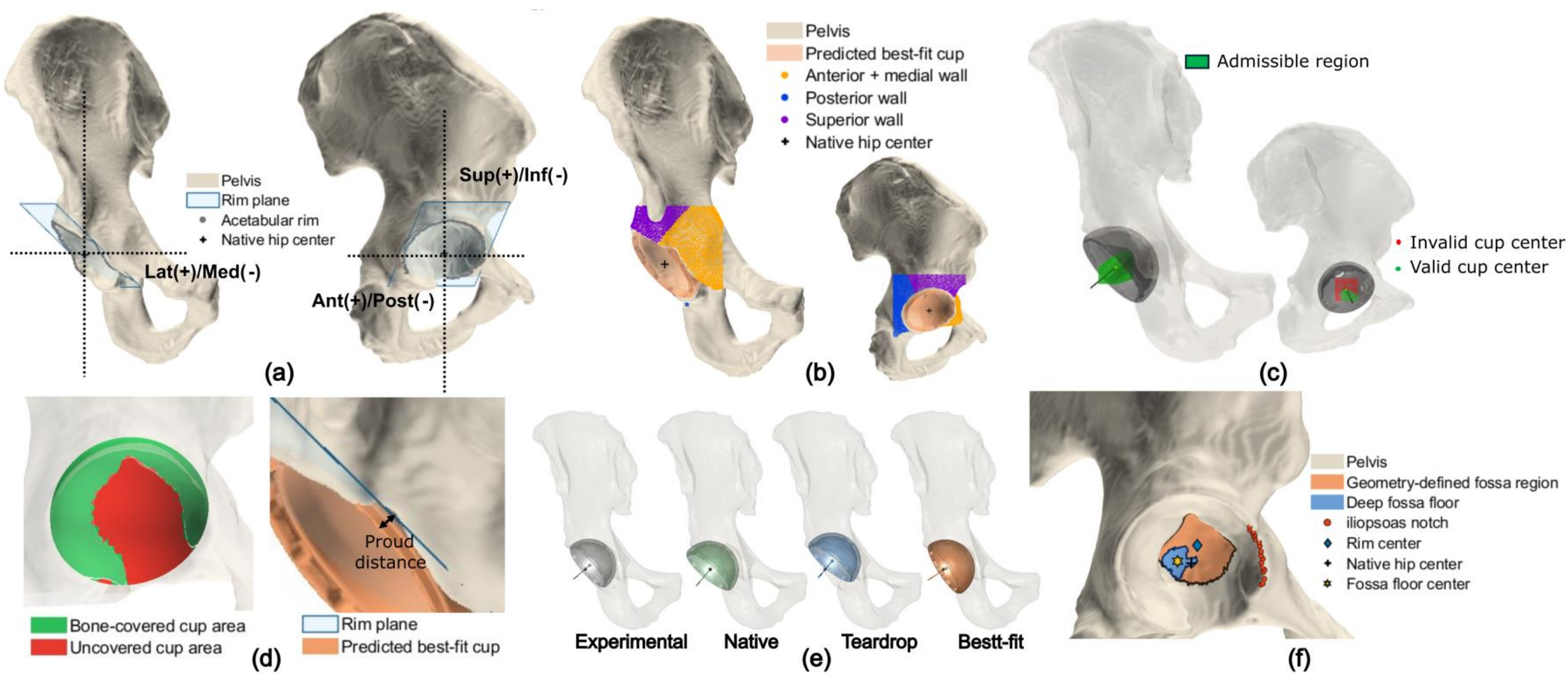
Patient-specific acetabular cup-placement framework. (a) Pelvic coordinate system, native hip center, and fitted rim plane. (b) Anterior-medial, posterior, and superior wall regions used for initial screening. (c) A representative wall-screened center region; final acceptance additionally requires containment and coverage evaluation. (d) Overall 3D bone coverage and anterior proud-distance definitions. Containment and prominence use area-weighted external cup-surface faces, not the cup perimeter. (e) Experimental, native-COR, teardrop, and best-fit placements; experimentally implanted cups are available only in the 24-hip cohort. (f) Rim center, fossa region, deepest fossa-floor region, and anatomical landmarks.

A best-fit plane was aligned to points along the periphery of the acetabular rim and the inner acetabular surface was isolated using local aperture and depth filters (Fig. 1a). The orientation of the rim periphery was described using a clock face, with 12 o’clock as superior, 3 o’clock as anterior. The superior (10:00–2:00), anterior-medial (2:00–5:00), and posterior (7:00-10:00) sectors of the acetabular rim were used in the placement algorithm (Fig. 1b). Radiographic inclination (RI) and anteversion (RA) of the acetabular rim were calculated using Murray’s definitions [21].

The full range of cup sizes (48–66 mm diameters in 2-mm increments) were evaluated for each specimen. For each cup size, potential cup centers were sampled on a 1-mm Cartesian grid extending ±10 mm from the native COR in the ML, AP, and SI directions (9,261 centers per size). Initial screening was performed with a cup inclination of 40° and anteversion of 15°. A cup center was classified as admissible when the periphery of the positioned cup did not intersect the anterior-medial, posterior, and superior walls of the pelvic bony anatomy (Fig. 1c).

The smallest cup size that was larger than the native acetabular rim diameter was selected as the initial candidate cup size. Larger cups were evaluated in 2-mm increments to 66 mm while admissible centers remained. At each cup center, inclination and anteversion were sampled in 1° increments within ±10° of the native values rounded to the nearest degree.

Candidate poses first had to satisfy an upper-surface containment criterion, with at least 90% of the cup surface from 9 to 3 o’clock lying deep to the acetabular rim plane. Next, three-dimensional bone coverage (3D BCR) was then calculated using radial ray–triangle intersections, as described in Methods 2.2. Candidate cup positions and orientations were considered valid when they met the upper-surface containment criterion and had a 3D BCR of at least 70% (Fig. 1d). The minimum 3D BCR of 70% was informed by the coverage criterion used by Feng et al. [18] and may not represent the clinical preferences of individual surgeons. Across all valid cup sizes and poses, the best-fit solution was identified as the valid cup position with the smallest 3D offset between the cup and native hip centers.

### 2.2 Placement Strategies and Geometric Measures

The same geometric measures were calculated for the experimentally implanted cups (in 24 hips) and for the three simulated placements (Fig. 1e). Best-fit placement used the selected size and pose from the planning algorithm. The two reference strategies used the cup size selected by the best-fit algorithm, with RI fixed at 40° and RA at 15°. For native-COR placement, the cup was centered at the native COR. For teardrop-referenced placement, the cup center was selected from the admissible candidate centers that placed the outer cup surface within 1 mm of the anterior-medial wall while maximizing 3D BCR.

Bone coverage was calculated using radial ray–triangle intersections with the pelvic mesh. Rays were cast from the cup center through an area-sampled nominal hemisphere, and pelvic intersections were paired to define bone entry–exit intervals. For ray *i*, *I_i_* equaled 1 when the cup radius lay within a bone interval and 0 otherwise. The area-weighted three-dimensional bone coverage ratio (3D BCR) was calculated as

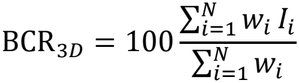

where *w_i_* is the surface-area weight associated with ray *i*.

Bone-removal volume was estimated using the same ray-based framework described earlier. Bone entry–exit intervals between the cup center and nominal reaming radius R were clipped to [0, R] and integrated over their corresponding solid-angle weights:

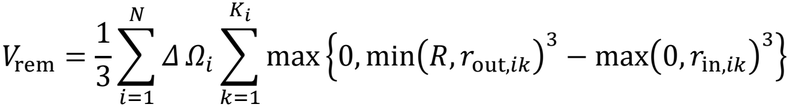

where *ΔΩ_i_* is the solid-angle weight associated with ray *i*, *r*_in,*ik*_, and *r*_out,*ik*_ are the entry and exit radii of interval *k*, and *K_i_* is the number of bone intervals along ray *i*.

Anterior prominence was calculated from the signed distances of external cup-face centroids from the native rim plane. Within the 2–5 o’clock sector, faces with a positive distance were classified as overhanging the acetabular margin. For each hip, maximum prominence, area-weighted mean prominence over the entire evaluated sector, and the fraction of that sector’s area with positive prominence were calculated (Fig. 1d).

Cup-center displacement from native anatomy was reported as signed ML, AP, and SI offsets and their Euclidean norm. Positive components indicated lateral, anterior, and superior displacement, respectively. Population orientation differences were calculated as cup angle minus the corresponding native acetabular angle.

At the selected best-fit cup size, the initial wall-screened region was defined as the union of 1-mm cubes centered on retained candidate centers. Its centroid was calculated as the mean of the retained center coordinates and expressed as signed ML, AP, and SI offsets from the native COR. The proportion of hips with the native COR inside this region was calculated. Native-COR clearance was the shortest distance from the native COR to the region boundary, with positive values inside and negative values outside.

### 2.3 Experimental Evaluation in 24 Hips

Twelve fresh-frozen pelvis-to-toe specimens (24 hips; six male and six female; age, 81 ± 11 years; body mass index, 26.1 ± 8.0 kg/m²) without prior hip surgery or osteoporosis underwent bilateral THA with PINNACLE SECTOR II acetabular cups (DePuy Synthes, Warsaw, IN). Two fellowship-trained orthopaedic surgeons performed the procedures through a posterior approach using plans generated in Ortoma Treatment Solution software (DePuy Synthes, Warsaw, IN). Preoperative CT images (0.6-mm slice thickness; 0.78 × 0.78-mm pixel spacing) were used to reconstruct the native bony anatomy. After implantation, the pelvis and cup were optically scanned (Space Spider, Artec 3D, Luxembourg) and registered to the preoperative CT model using the remaining native pelvic bone.

The registered implanted cup provided the reference center, orientation, and nominal size for comparison with the independently determined best-fit, native-COR, and teardrop placements. Center agreement was quantified as the 3D Euclidean distance between simulated and implanted centers. Anteversion and inclination differences were calculated as simulated minus implanted angles. For each hip, the placement with the smallest center distance was identified, with ties reported separately. Bone coverage, modeled bone-removal volume, and anterior prominence were also calculated for the implanted cups.

In the experimental cohort, the admissible cup positions were compared to the experimentally implanted cup and the virtual position with the smallest root-mean-square (RMS) distance to the experimentally implanted cup was identified.

### 2.4 Population Application in 200 Hips

The population analysis included 200 native hips from 100 specimens without prior hip surgery or osteoporosis (39% female; age, 72 ± 11 years; height, 170 ± 8 cm; weight, 66.7 ± 16.3 kg). For each hip, the feasible cup positions and the native-COR, teardrop, and best-fit placements were evaluated. The population comparison summarized native-relative center and orientation differences, 3D BCR, bone-removal volume, mean anterior prominence, and proud-area fraction.

Associations between acetabular morphology and native-COR placement measures were evaluated in the 200-hip cohort. For each hip, the selected best-fit cup size was positioned at the native COR at 40° inclination and 15° anteversion. Cup orientation was held constant to assess associations between acetabular morphology and geometric fit. Twenty-four CT-derived anatomical variables describing acetabular orientation and depth, rim-center geometry and anterior rim deficit, fossa-floor morphology, and the iliopsoas-notch region were automatically calculated (Table 1). The acetabular fossa was identified as the central depressed region of the inner acetabular surface, the fossa floor as its deepest 15%, and the fossa-floor center as the area-weighted centroid of the floor region (Fig. 1f). Signed positions were expressed in the pelvic coordinate system and normalized by rim diameter where indicated.

**Table 1.** CT-derived acetabular morphological descriptors used in the population-level analysis. Signed positional variables are expressed in the standardized pelvic coordinate system and normalized by rim diameter where indicated.

| **Category** | **Anatomical features** | **Representation** | **No. of variables** |
|---|---|---|---|
| Acetabular descriptors | Acetabular version; acetabular inclination; acetabular depth; version and inclination mismatch; depth ratios | Scalar | 6 |
| Acetabular rim | Rim-center ML, AP, and SI offsets; rim width; depth–width ratio; 2–5 o’clock rim-sector mean, P95, maximum, and positive-mean rim deficit | Signed offsets normalized by rim diameter; scalar | 9 |
| Fossa morphology | Fossa-floor-center ML, AP, and SI offsets; fossa depth; fossa-floor-center-to-native-COR distance; fossa-region and floor surface areas | Rim-diameter-normalized coordinates; scalar | 7 |
| Iliopsoas-notch morphology | Iliopsoas-notch width and clock-face center | Scalar; clock-hour location | 2 |
| **Total** |  |  | **24** |

Abbreviations: AP, anteroposterior; COR, center of rotation; ML, mediolateral; P95, 95th percentile; SI, superoinferior.

Anterior rim profiles were projected in the AP view relative to the chord joining the 2–4 o’clock sector endpoints. The broader 2–5 o’clock sector was used for rim-deficit and prominence measures. Profiles were classified hierarchically, anterior rims with a maximum chord deviation <1 mm were classified as flat. Among non-flat profiles, irregular morphology was assigned when a profile contained two or more qualifying peaks or valleys according to the prespecified detection criteria. The remaining regular profiles were classified as angular or curved according to their relative fit to triangular and quadratic reference shapes. The classification framework was informed by previously described variation in anterior acetabular rim morphology [17,22].

### 2.5 Statistical Analysis

Analyses were performed in MATLAB (MathWorks, Natick, MA). Geometric outcomes were summarized as median [25th, 75th percentiles]. Means ± standard deviations were retained for specimen characteristics and retrospective surface RMS distance. Statistical significance was set at p < 0.05 for primary tests and q < 0.05 after false-discovery-rate correction. Differences among the four repeated placement conditions were assessed with Friedman tests. Significant overall effects were followed by paired Wilcoxon signed-rank tests with Holm adjustment.

For the 200-hip analysis, Pearson correlations were calculated between anatomical features and native-COR placement measures, with Benjamini–Hochberg correction across all unique feature–measure tests. Differences among the four anterior rim-profile groups were assessed using Welch’s one-way ANOVA to accommodate unequal group sizes and variances.

## 3. Results

### 3.1 Experimental Evaluation in 24 Hips

The experimentally implanted center was a median 3.40 [2.41, 5.22] mm from the native hip center. Signed offsets were −2.49 [−4.51, −0.39] mm in ML, −0.45 [−1.35, 0.50] mm in AP, and 0.40 [−0.99, 3.07] mm in SI (Fig. 2, upper left). Center and orientation offsets relative to native anatomy in the 24-hip experimental cohort are shown in Supplementary Fig. S1.

**Fig. 2.**
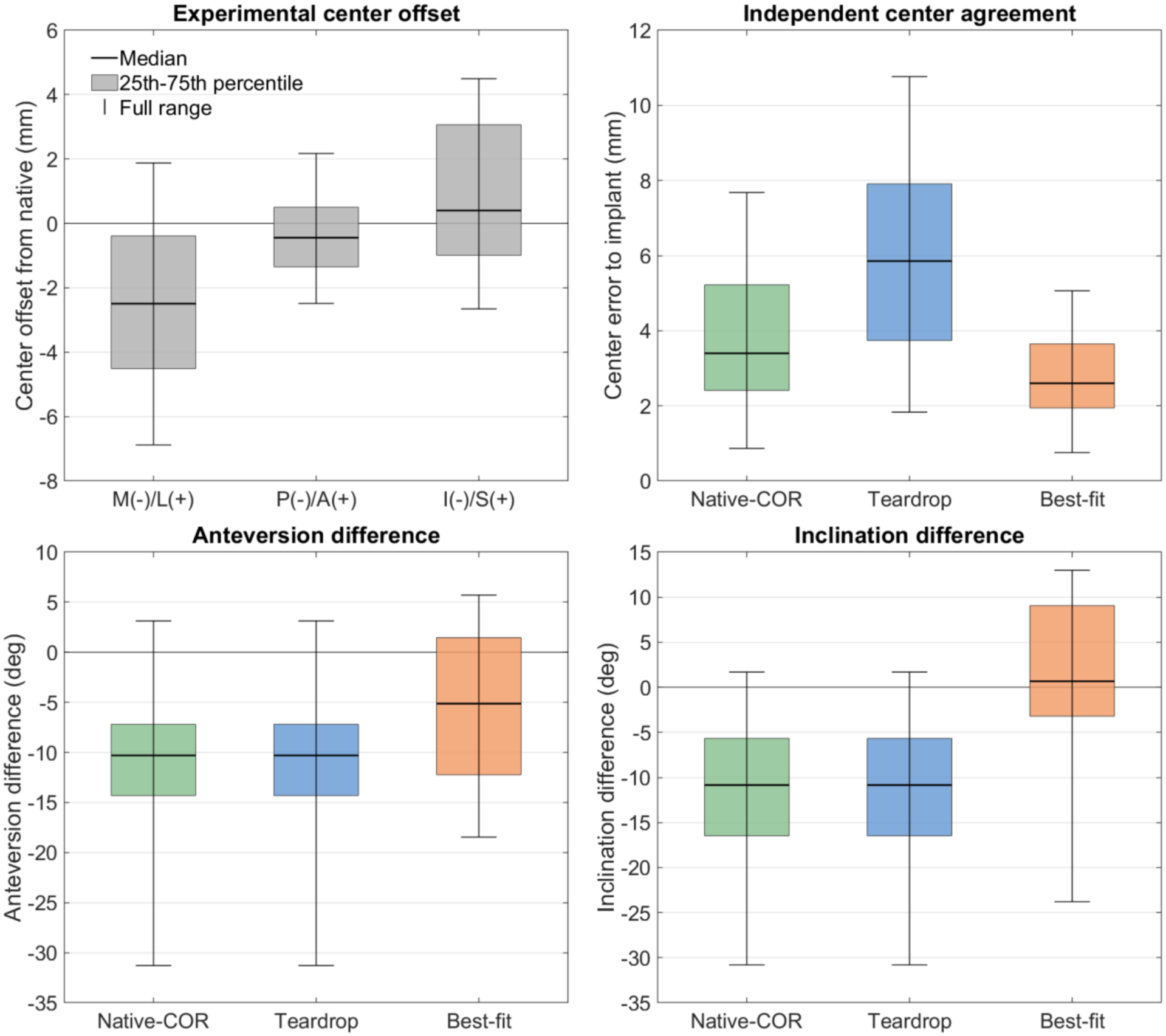
Experimental evaluation in 24 hips. Upper left: signed implanted-center offsets from the native COR in ML, AP, and SI. Upper right: 3D distance from each independently specified strategy center to the implanted center. Lower left and lower right: anteversion and inclination differences, respectively, calculated as placements minus implanted angle. Positive ML, AP, and SI indicate lateral, anterior, and superior displacement.

Median center distance from the experimentally implanted cup was 2.60 [1.94, 3.65] mm for independent best-fit placement, 3.40 [2.41, 5.22] mm for native-COR placement, and 5.85 [3.74, 7.91] mm for teardrop placement (Fig. 2, upper right). Best-fit was uniquely closest in 12 of 24 hips (50.0%), native-COR in five (20.8%), and teardrop in two (8.3%). Best-fit and native-COR tied in the remaining five hips (20.8%).

Relative to the implanted cup, median best-fit anteversion and inclination differences were −5.13° [−12.24°, 1.46°] and 0.67° [−3.21°, 9.07°], respectively. Native-COR and teardrop placements shared the same fixed orientation and therefore had identical angle differences: −10.30° [−14.32°, −7.19°] in anteversion and −10.85° [−16.48°, −5.66°] in inclination (Fig. 2, lower panels).

In the 24-hip experimental cohort, median 3D BCR was 77.42% [73.03%, 83.98%] and median modeled bone-removal volume was 5.45 [3.99, 6.96] cm³. The per-hip mean anterior prominence had a median of 1.05 [0.77, 1.64] mm, and the median proud-area fraction was 27.30% [22.48%, 34.00%] (Supplementary Fig. S2). A representative comparison of the four placement conditions is shown in Supplementary Fig. S3.

Experimentally implanted cup placement was consistently reproduced within the admissible region. Using the implanted cup size, the best-matching candidate showed a mean RMS surface distance of 1.43 ± 0.17 mm from the experimentally implanted cup, ranging from 1.25 to 2.05 mm across the 24 hips (Fig. 3). The independently selected best-fit cup size matched the implanted size in eight of 24 hips (33.3%); 18 (75.0%) were within ±2 mm and 24 (100%) were within ±4 mm (Fig. 4).

**Fig. 3.**
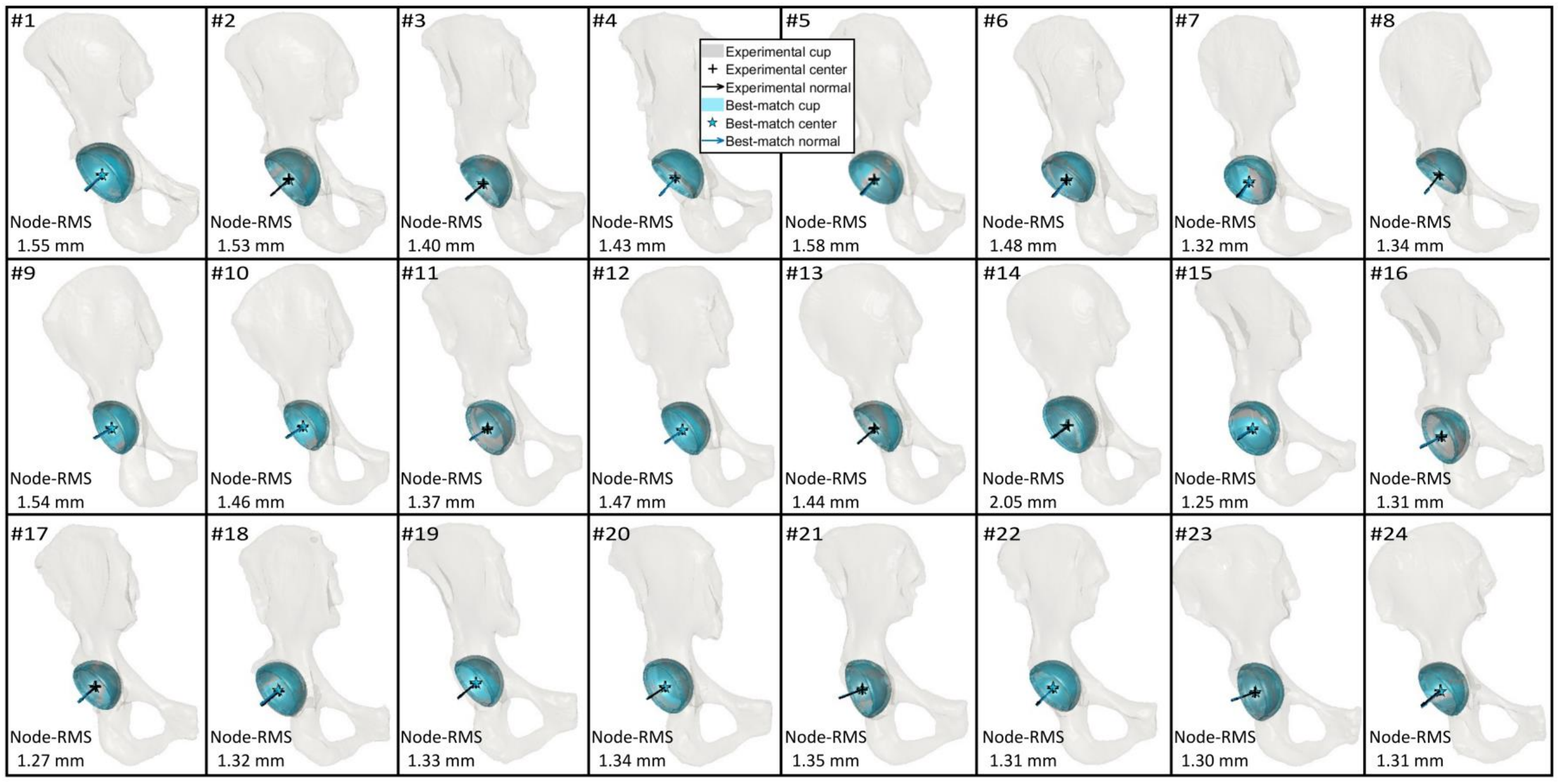
Postoperative-guided reconstruction of implanted placement in 24 hips. Gray surfaces and black markers show the reconstructed experimental cup and center; cyan surfaces and markers show the best-matching candidate at the known implanted nominal size. Each panel reports node-based RMS distance from candidate to experimental cup surface.

**Fig. 4.**
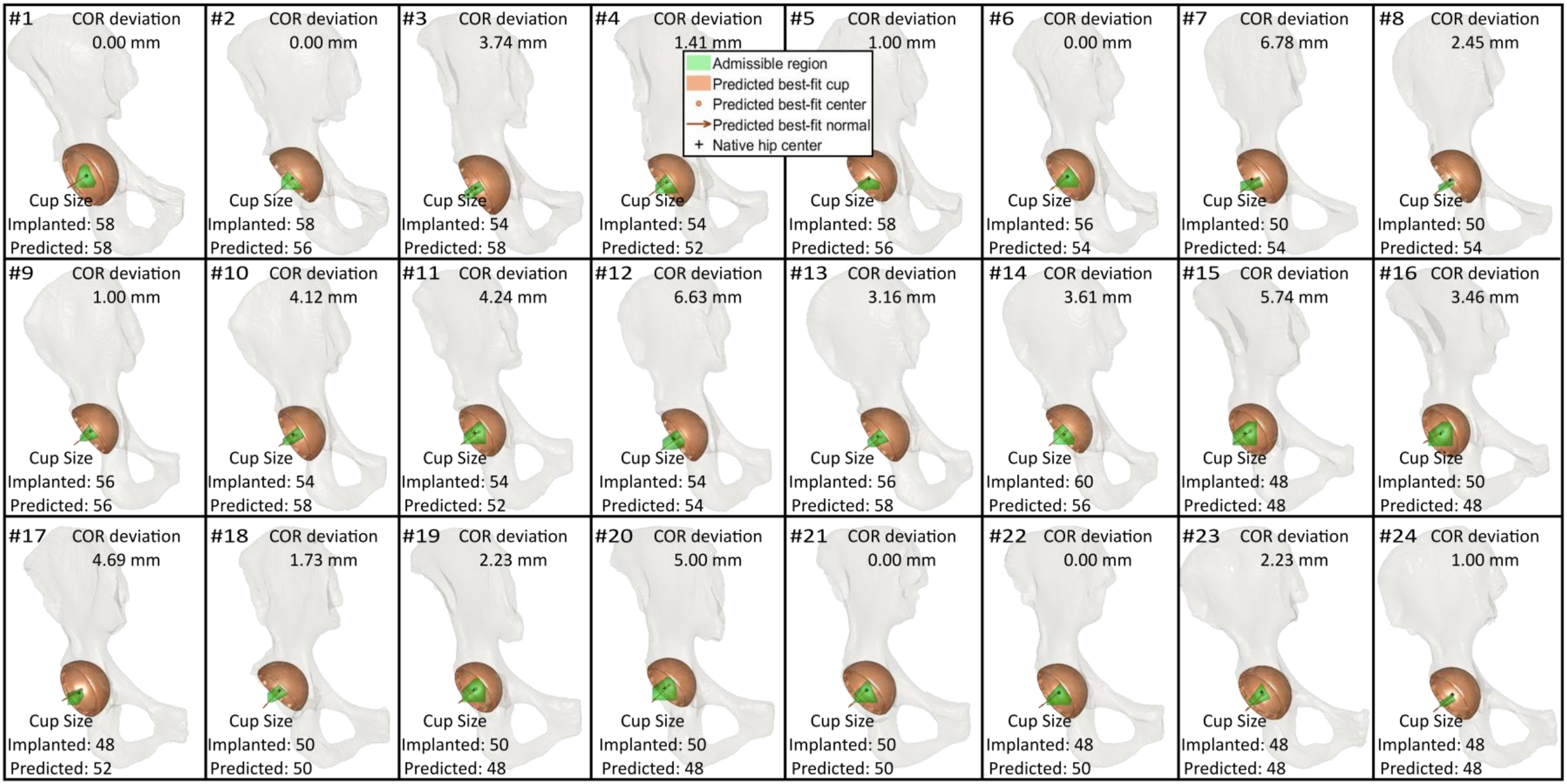
Best-fit cup placement and nominal size comparison in the 24-hip experimental cohort. Orange surfaces show selected best-fit cups, green regions show initially wall-screened center sets, and black markers identify the native COR. Reported COR deviations are Euclidean distances from selected center to native COR.

### 3.2 Feasible Cup-Center Regions in 200 Hips

The native COR lay within the initial wall-screened region at the selected cup size in 183 of 200 hips (91.5%) and outside it in 17 (8.5%). Median region-centroid displacement was 0.33 [−0.72, 2.06] mm in ML, 0.18 [−0.66, 1.27] mm in AP, and −2.21 [−3.38, −1.40] mm in SI (Fig. 5, left).

**Fig. 5.**
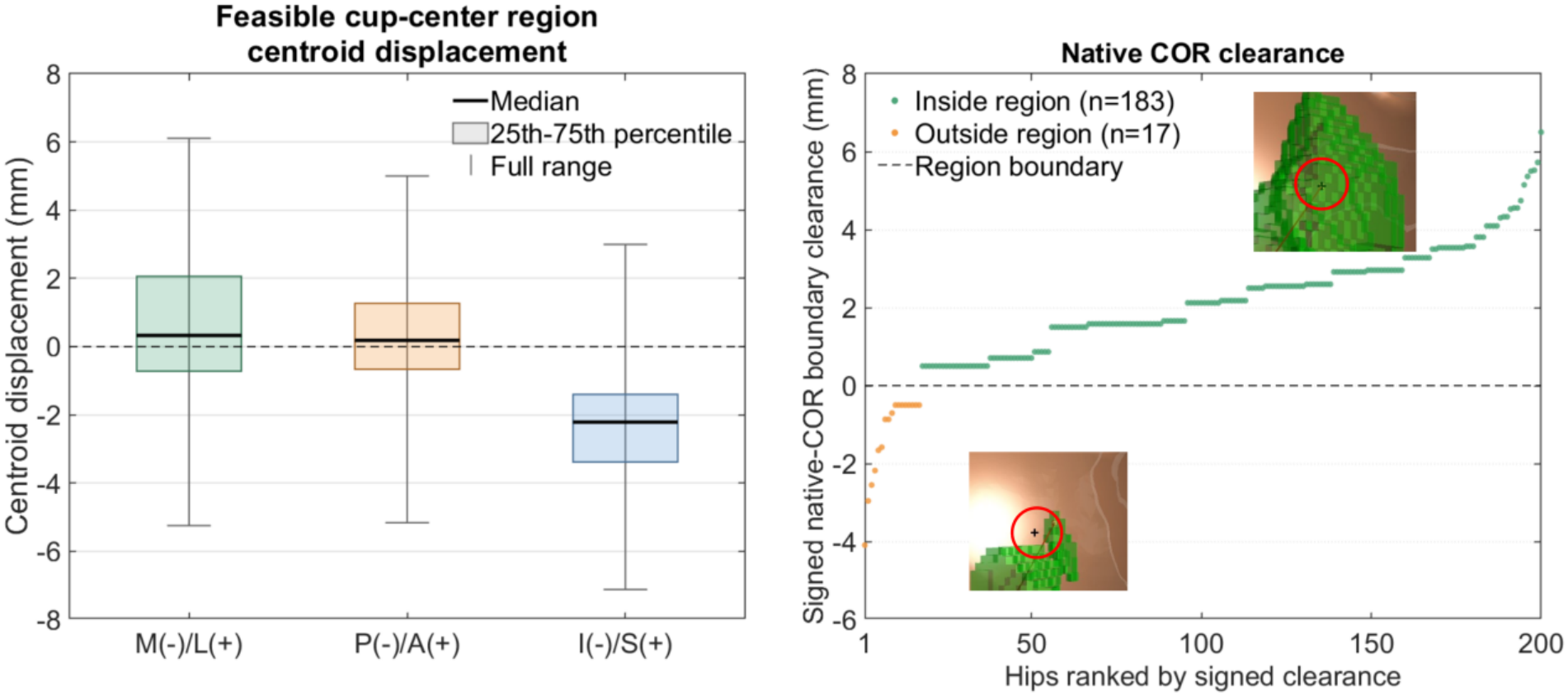
Feasible wall-screened cup-center regions in 200 hips at each hip’s selected best-fit size. Left: region-centroid offsets from the native COR; positive ML, AP, and SI indicate lateral, anterior, and superior displacement. Right: signed native-COR distance to the voxel-region boundary, sorted from smallest to largest.

Median signed native-COR boundary clearance across all hips was 2.12 [0.79, 2.96] mm. It was 2.18 [1.50, 2.96] mm for hips inside the region and −0.71 [−1.79, −0.50] mm for hips outside (Fig. 5, right). The outside distances ranged from −4.09 to −0.50 mm. Corresponding feasible region results for the 24-hip experimental cohort are shown in Supplementary Fig. S4.

### 3.3 Geometric Trade-Offs Among Placement Strategies in 200 Hips

Median teardrop offsets from the native COR were −3.00 [−6.00, 0.00] mm in ML, 0.00 [−1.00, 2.00] mm in AP, and 7.00 [5.00, 9.00] mm in SI. Corresponding best-fit offsets were 0.00 [−2.00, 0.00], 0.00 [−1.00, 0.00], and 0.00 [0.00, 1.00] mm. Median 3D displacement was 8.43 [6.16, 10.56] mm for teardrop and 1.41 [0.00, 3.53] mm for best-fit placement (Fig. 6, upper panel). Best-fit selected the native center in 60 hips (30.0%) and a center within 5 mm in 173 (86.5%).

**Fig. 6.**
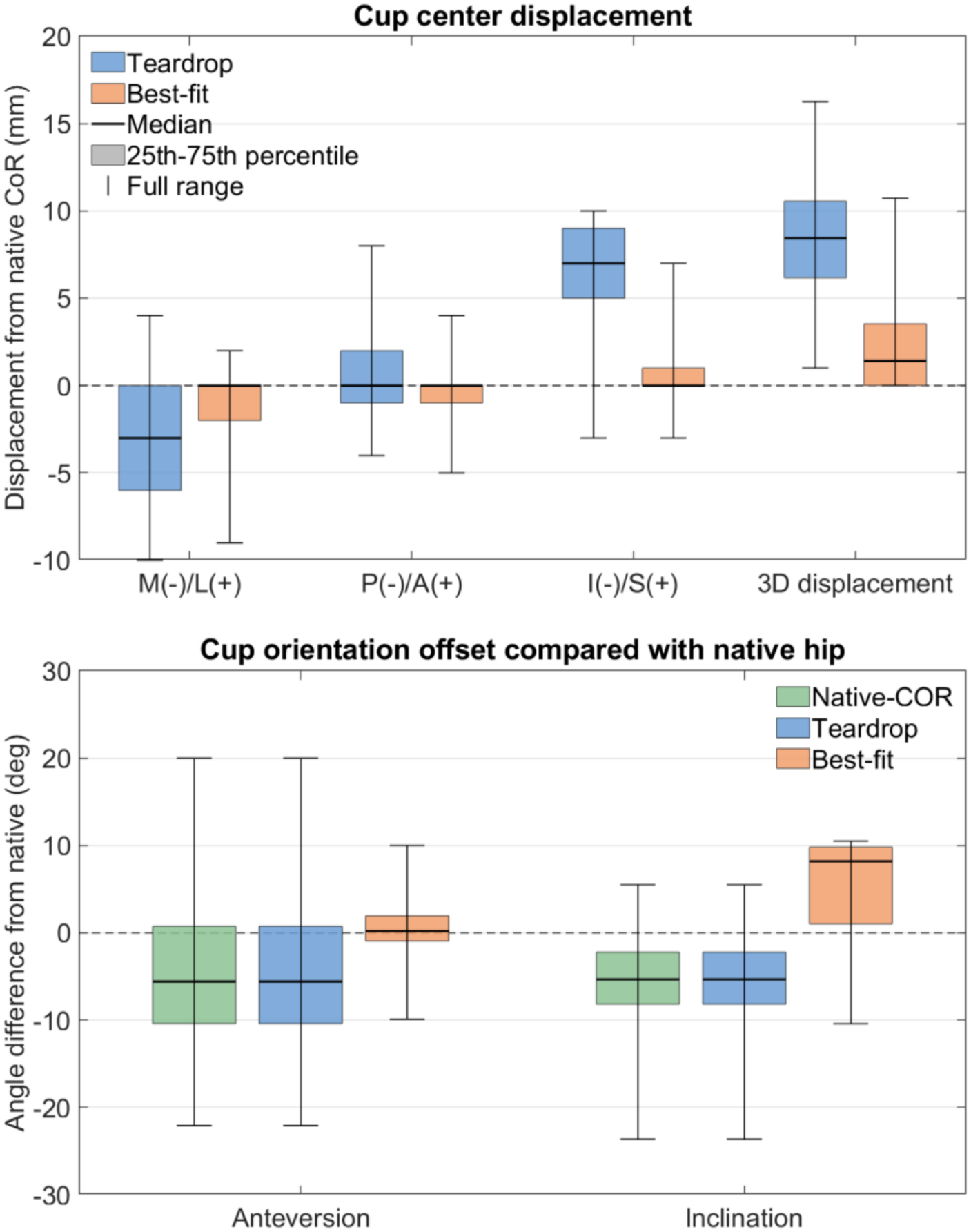
Center and orientation differences from native anatomy in 200 hips. Upper panel: signed ML, AP, and SI offsets and 3D displacement for teardrop and best-fit placements. Lower panel: cup anteversion and inclination minus the corresponding native acetabular angles for all three strategies.

Median best-fit anteversion and inclination differences from native acetabular orientation were 0.20° [−0.94°, 1.97°] and 8.19° [1.03°, 9.82°], respectively. Both fixed-orientation reference strategies had median differences of −5.58° [−10.39°, 0.76°] in anteversion and −5.33° [−8.16°, −2.21°] in inclination (Fig. 6, lower panel).

Teardrop placement had the highest median overall 3D BCR, 95.56% [90.86%, 99.53%], compared with 80.41% [73.61%, 88.62%] for best-fit and 72.54% [63.34%, 83.37%] for native-COR placement. Median bone-removal volume followed the same order: 15.95 [13.21, 19.81], 5.57 [4.60, 7.02], and 4.06 [2.64, 6.09] cm³, respectively (Fig. 7, lower panels). All three placement pairs differed for both outcomes (all Holm-adjusted p < 0.001).

**Fig. 7.**
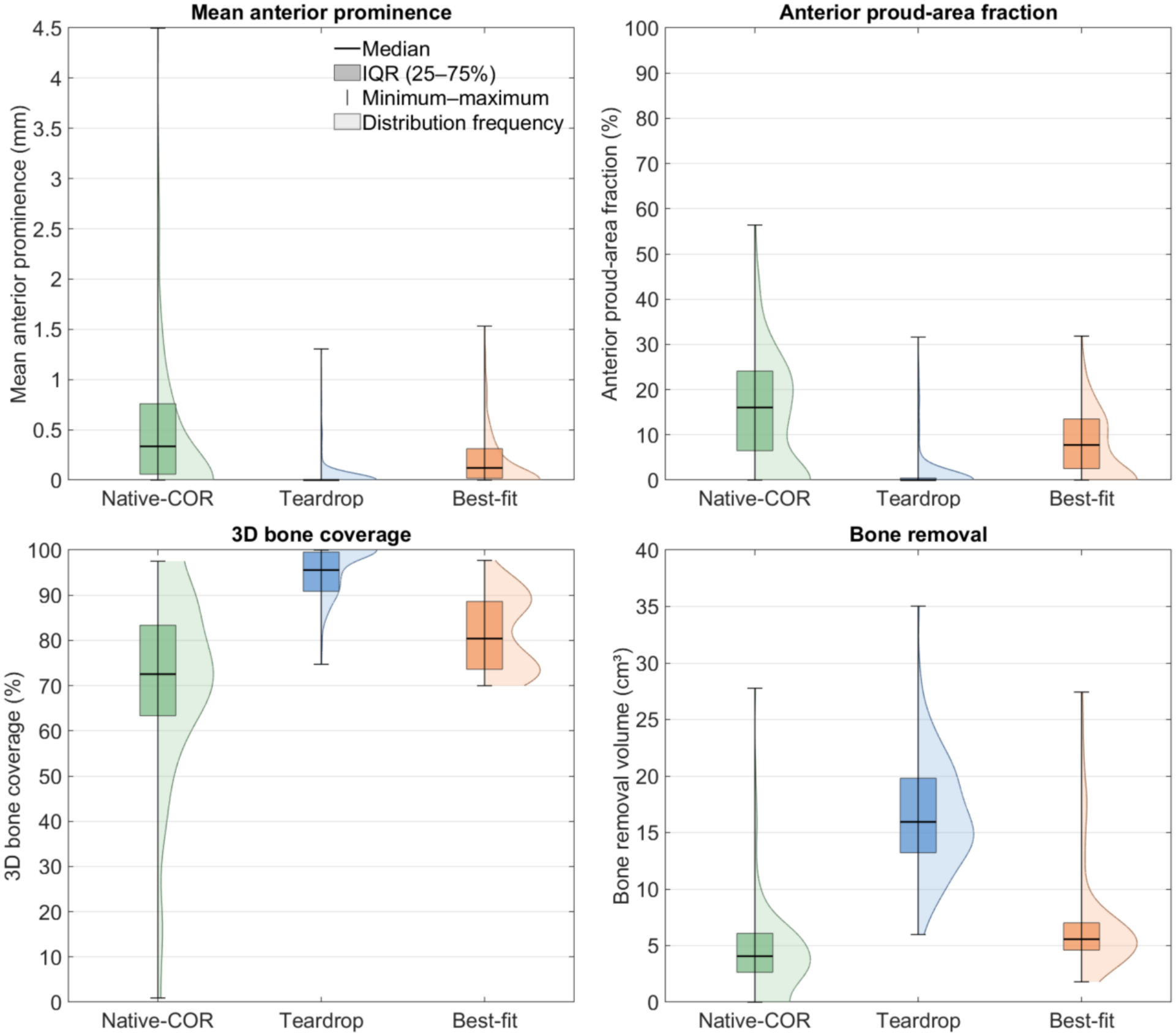
Geometric outcomes of native-COR, teardrop, and best-fit placement in 200 hips. Upper left: area-weighted mean anterior prominence per hip. Upper right: anterior proud-area fraction. Lower left: overall 3D bone coverage. Lower right: modeled bone-removal volume.

The per-hip mean anterior prominence had a median of 0.335 [0.057, 0.760] mm for native-COR placement, 0.121 [0.018, 0.312] mm for best-fit placement, and 0.000 [0.000, 0.001] mm for teardrop placement. Corresponding proud-area fractions were 16.04% [6.48%, 24.09%], 7.76% [2.53%, 13.50%], and 0.00% [0.00%, 0.44%] (Fig. 7, upper panels). All three placement pairs differed for both outcomes (all adjusted p < 0.001).

### 3.4 Associations Between Anatomy and Native-COR Placement Measures

Several rim- and fossa-floor measures were associated with the geometric measures of native-COR placement (Fig. 8). A more lateral normalized rim center was associated with lower maximum proud distance, mean proud distance, and proud-area fraction (r = −0.74, −0.62, and −0.71, respectively), but with greater bone removal and 3D BCR (r = 0.40 and 0.58). A more superior rim center was associated with greater anterior prominence (r = 0.57–0.69) and lower bone removal and 3D BCR (r = −0.30 and −0.54, respectively).

**Fig. 8.**
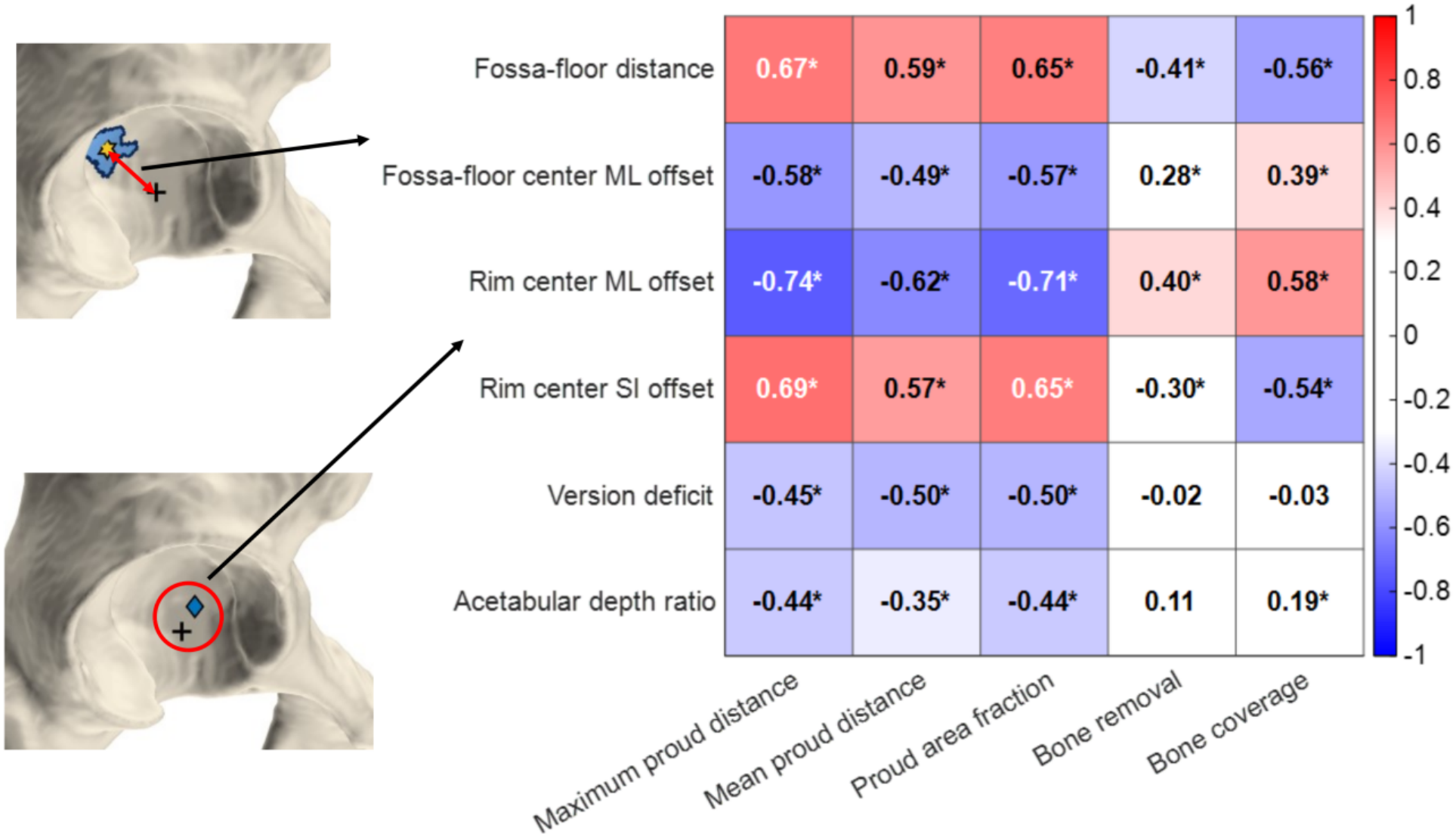
Descriptive relationships between acetabular anatomy and current native-COR placement measures in 200 hips. Cells report Pearson coefficients for six selected descriptors and five geometric outcomes, including overall 3D bone coverage. Red and blue indicate positive and negative correlations.

Greater fossa-floor-center-to-native-COR distance was associated with greater anterior prominence (r = 0.59–0.67), lower bone removal (r = −0.41), and lower 3D BCR (r = −0.56). A more lateral fossa-floor center was associated with lower anterior prominence (r = −0.49 to −0.58) and greater bone removal and 3D BCR (r = 0.28 and 0.39, respectively). Greater native acetabular version relative to the fixed 15° cup anteversion and greater normalized acetabular depth were also associated with lower anterior prominence. Figure 8 displays anatomical descriptors that had at least one association meeting the prespecified effect-size (|r| ≥ 0.3) and false-discovery-rate criteria (q ≤ 0.05). Other acetabular descriptors, including local anterior rim-deficit and iliopsoas-notch descriptors, did not meet both the prespecified effect-size and false-discovery-rate criteria.

### 3.5 Exploratory Rim-Profile Morphology in 200 Hips

Anterior rim profiles were classified as Curved (n = 121), Angular (n = 39), Irregular (n = 31), or Flat (n = 9). The Irregular group had the highest median hip-level mean proud distance (0.58 mm) and proud-area fraction (22.4%, Fig. 9). However, Welch’s ANOVA showed no significant differences among groups in mean proud distance (p = 0.710), proud-area fraction (p = 0.666), bone-removal volume (p = 0.301), or 3D BCR (p = 0.550).

**Fig. 9.**
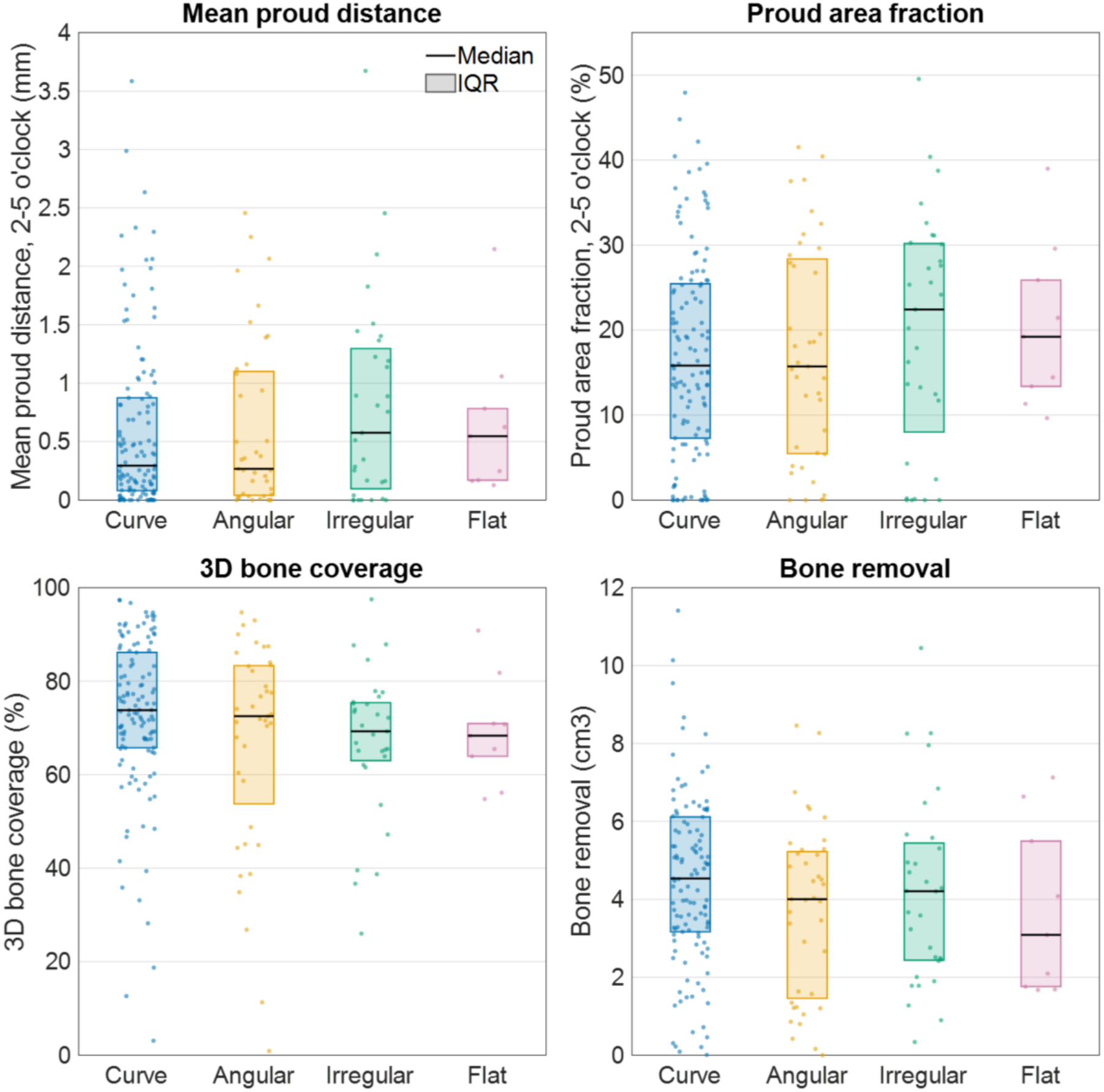
Exploratory rim-profile groups and current native-COR placement measures in 200 hips. Retained classifications comprise Curved (n = 121), Angular (n = 39), Irregular (n = 31), and Flat (n = 9). Upper panels show mean anterior prominence and proud-area fraction; lower panels show overall 3D bone coverage and modeled bone removal.

## 4. Discussion

This study developed and retrospectively evaluated an anatomy-constrained framework that maps the patient-specific set of admissible acetabular cup centers. Within the prespecified search domain, each hip had a distinct set of centers that satisfied the wall constraints, and the best-matching candidates reproduced the experimentally implanted cups with a mean surface RMS distance of 1.43 mm (Fig. 3). Unlike methods that return one preferred pose [12,23], this framework first retains the anatomically available center set and then applies coverage and reconstruction objectives to select a final pose. This separation preserves alternatives and allows the final choice to reflect the reconstruction objective.

Restoration of the native COR was generally achievable but remained constrained. The native COR was feasible for the algorithm-selected size in 183 of 200 hips. However, the proportion of evaluated cup poses that were admissible varied widely, ranging from 0.12% to 61.22%. The small median boundary clearance (2.12 mm) indicated that the native COR was often close to the region boundary. The inferior displacement of the region centroid further showed that the available center set was not centered on the native COR. Because the screening procedure included superior, anterior-medial, and posterior wall constraints but no explicit inferior constraint, this displacement may partly reflect the current definition of the admissible region rather than anatomical variation alone. Further biomechanical and clinical validation is needed to determine whether an additional inferior constraint should be incorporated. Cup size also changed the available region. In 16 hips with different algorithm-selected and implanted sizes, the smaller component produced more admissible centers and greater native-COR clearance. These findings suggest that the admissible region depends on the interaction between acetabular anatomy and implant dimensions rather than on anatomy alone. This geometric sensitivity should not be interpreted as support for undersizing, because bone quality, reaming behavior, press-fit requirements, and surgeon judgment were not modeled.

Within this constrained space, the best-fit solution prioritized native-COR restoration only after the wall, containment, and coverage requirements had been met. Best-fit placement selected the native center in 60 of 200 hips (30.0%) and a center within 5 mm in 173 hips (86.5%), with a median displacement of 1.41 mm. In the experimental cohort, best-fit placement showed the smallest displacement from the experimentally implanted cup among the three virtual placement strategies, while neither 3D BCR nor modeled bone removal differed significantly between best-fit and experimental placement. Because similarity to the implanted cup was not included in the best-fit objective, the comparable coverage and modeled bone removal suggest that patient-specific anatomical constraints contributed to this agreement. CT-based 3D planning and planning-assisted placement have generally improved the accuracy of component sizing and cup positioning relative to conventional methods [8–11,24]. Building on these methods, our framework identifies anatomically admissible cup-center positions and selects the position closest to the native COR. Restoration of the hip center has both biomechanical and clinical relevance. Hip-center displacement alters muscle moment arms [25], superior placement has been associated with higher loosening rates in dysplastic hips [26]. And closer restoration of the native acetabular COR has been associated with a greater likelihood of achieving clinically meaningful improvement in HOOS JR scores [27].

The comparison of placement strategies shows why cup translation should not be judged by coverage or COR restoration alone. Native-COR placement required the least modeled bone removal but provided the lowest 3D BCR. In contrast, computational teardrop-referenced placement produced the greatest coverage and reduced median anterior prominence to near zero, but its median estimated bone removal (15.95 cm³) was more than twice that of experimental and best-fit placement. Its medial and superior COR shifts were consistent with changes reported for teardrop- or true-floor positioning and conventional floor reaming [28,29]. Thus, moving the cup toward the anterior-medial floor increased containment but also placed more acetabular bone within the modeled reaming envelope and displaced the reconstructed hip center. Best-fit placement lay between the fixed reference strategies and closely matched experimental placement in coverage and modeled bone removal. In this cohort, no single placement strategy optimized all evaluated geometric measures. Patient-specific planning may be most useful not for defining a universal target, but for balancing competing priorities of COR restoration, coverage, bone preservation, and anterior containment.

The 200-hip analysis helped explain why the same placement target produced different geometric consequences among hips. The strongest associations involved the rim and fossa-floor positions relative to the native COR. A more lateral rim center was associated with greater coverage and bone removal but less anterior prominence, whereas a more superior rim center was associated with lower coverage and greater prominence. The rim center describes the acetabular opening, while the fossa-floor center describes the deepest central region of the socket. Their positions relative to the native COR therefore capture different aspects of cup containment. Greater separation between the fossa-floor center and the native COR was associated with lower coverage and greater prominence (Fig. 8), whereas a more lateral fossa-floor center showed the opposite pattern. Together, these findings suggest that the native COR cannot be interpreted independently of the surrounding socket geometry. Two hips may have the same target center and cup orientation but differ substantially in coverage and anterior prominence because the acetabular opening and deep socket are positioned differently around that center. Although regional and asymmetric variations in acetabular contour are well documented [15–17,22,30], the anterior rim-profile groups did not differ in the evaluated geometric placement measures, and the local anterior rim-deficit and iliopsoas-notch descriptors did not show consistent associations with the evaluated placement measures. This does not imply that local anterior anatomy is unimportant. Rather, the local descriptors capture selected aspects of the anterior acetabulum, while the profile categories compress a continuous three-dimensional contour into a single label. These approaches may therefore not fully represent the magnitude and direction of the socket geometry relative to the native COR. The stronger and more consistent associations observed for the rim- and fossa-floor-center coordinates suggest that global spatial relationships may be more informative for planning, although the small and unequal profile groups, particularly the nine Flat hips, limit this comparison.

Native acetabular version and depth provided additional information about anterior containment. Even at a fixed cup orientation, anterior containment varies with the relationship between component orientation and native socket geometry. The version deficit was moderately associated with lower maximum, mean, and area-based prominence. This agrees with prior work indicating that native-to-component version difference is more informative for iliopsoas impingement than component version alone [31], and a greater acetabular depth ratio showed a similar but weaker pattern. These geometric differences may be clinically relevant because anterior cup overhang and CT-measured prominence have been associated with iliopsoas impingement [2,32], while cup oversizing has been linked to postoperative pain [33]. Thus, the same nominal cup orientation may remain contained in one acetabulum but extend beyond the anterior rim in another. However, the present analysis quantified bony prominence rather than tendon contact or clinical symptoms.

Several limitations should be considered. First, the experimental cohort included 24 hips from 12 older cadaveric specimens, two surgeons, one implant design, and one surgical approach, which limits generalizability. Second, the model was geometry based and did not include bone density, press-fit mechanics, reamer deformation, cartilage, labrum, or soft-tissue constraints. Third, bone-removal volume was estimated from the computational reaming envelope rather than measured experimentally, and anterior prominence did not model the iliopsoas tendon directly. Finally, the wall constraints, fossa descriptors, and rim-profile categories were computational definitions that required independent validation. The 70% BCR requirement, 5-mm COR tolerance, and prominence measures were planning or descriptive metrics rather than clinical decision thresholds.

In conclusion, native acetabular anatomy constrained a patient-specific region of feasible cup centers, and experimentally implanted cups could be closely reproduced within that region. Cup translation had different effects on COR restoration, coverage, modeled bone removal, and anterior prominence. Rim and fossa-floor position helped explain both bone-related and anterior-containment trade-offs, whereas native version and acetabular depth were more specifically related to anterior prominence. Mapping the feasible region may provide an anatomical basis for comparing feasible reconstructions before a final target is selected.

---

**Fig. S1.**
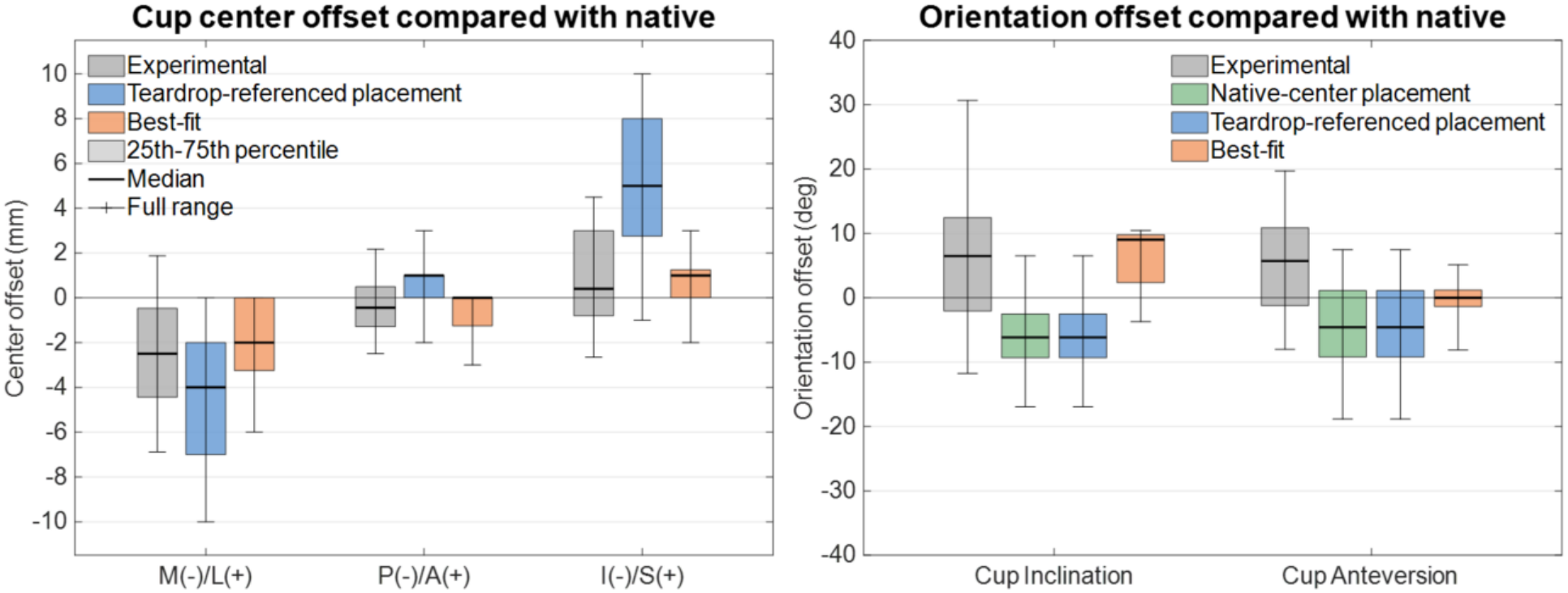
Supplemental center and orientation offsets in the 24-hip experimental cohort. Left: signed ML, AP, and SI offsets from the native COR for experimental, teardrop, and best-fit placements. Right: inclination and anteversion differences from native acetabular orientation for all four conditions.

**Fig. S2.**
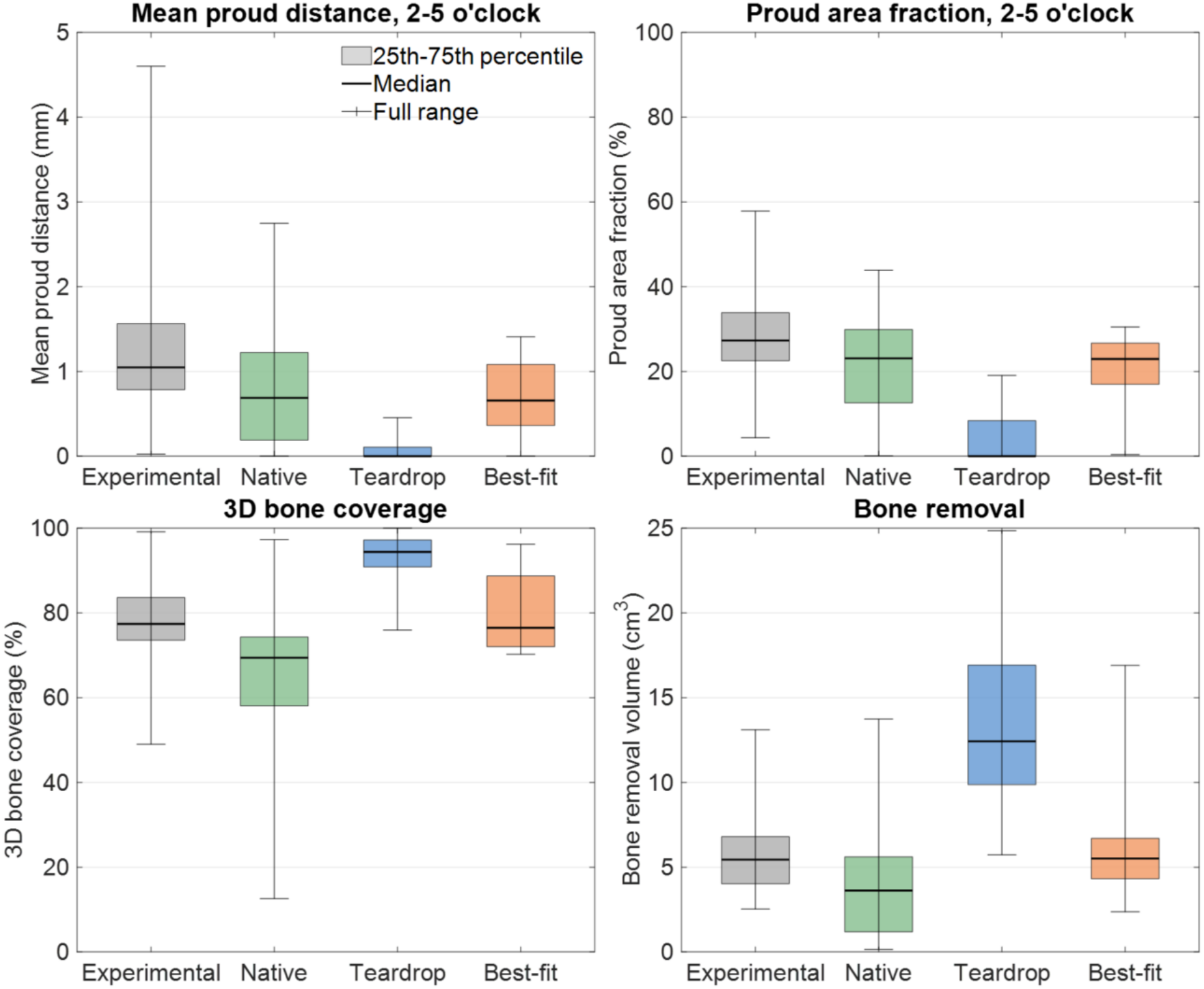
Geometric trade-offs among acetabular cup-placement strategies in the experimental cohort. Hip-level mean anterior proud distance, proud-area fraction within the 2–5 o’clock sector, 3D bone coverage ratio (BCR), and estimated bone-removal volume are shown for experimental, native-COR 40°/15°, teardrop-referenced 40°/15°, and anatomy-constrained best-fit placements.

**Fig. S3.**
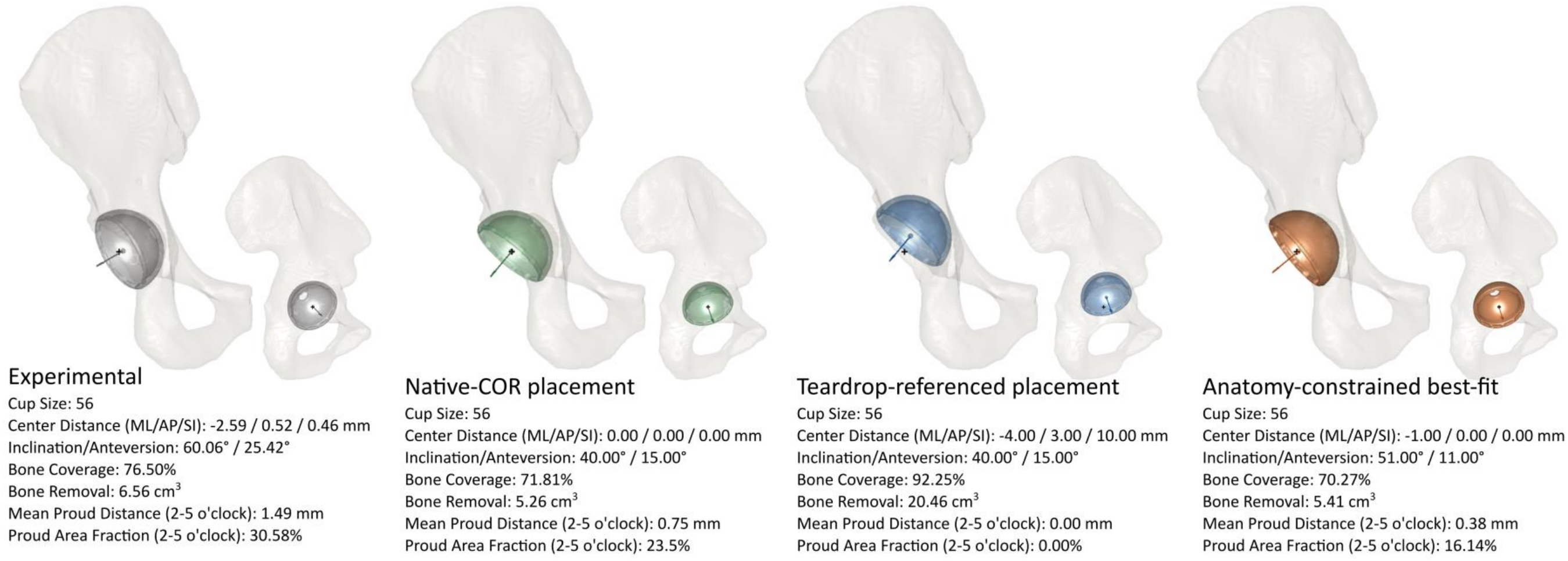
Representative four-placement comparison from the 24-hip experimental cohort. Experimental, native-COR, teardrop, and best-fit cups are shown with their nominal sizes and orientations. Signed ML, AP, and SI offsets are relative to the native COR. Measures include overall 3D bone coverage, modeled bone-removal volume, mean anterior proud distance, and proud-area fraction.

**Fig. S4.**
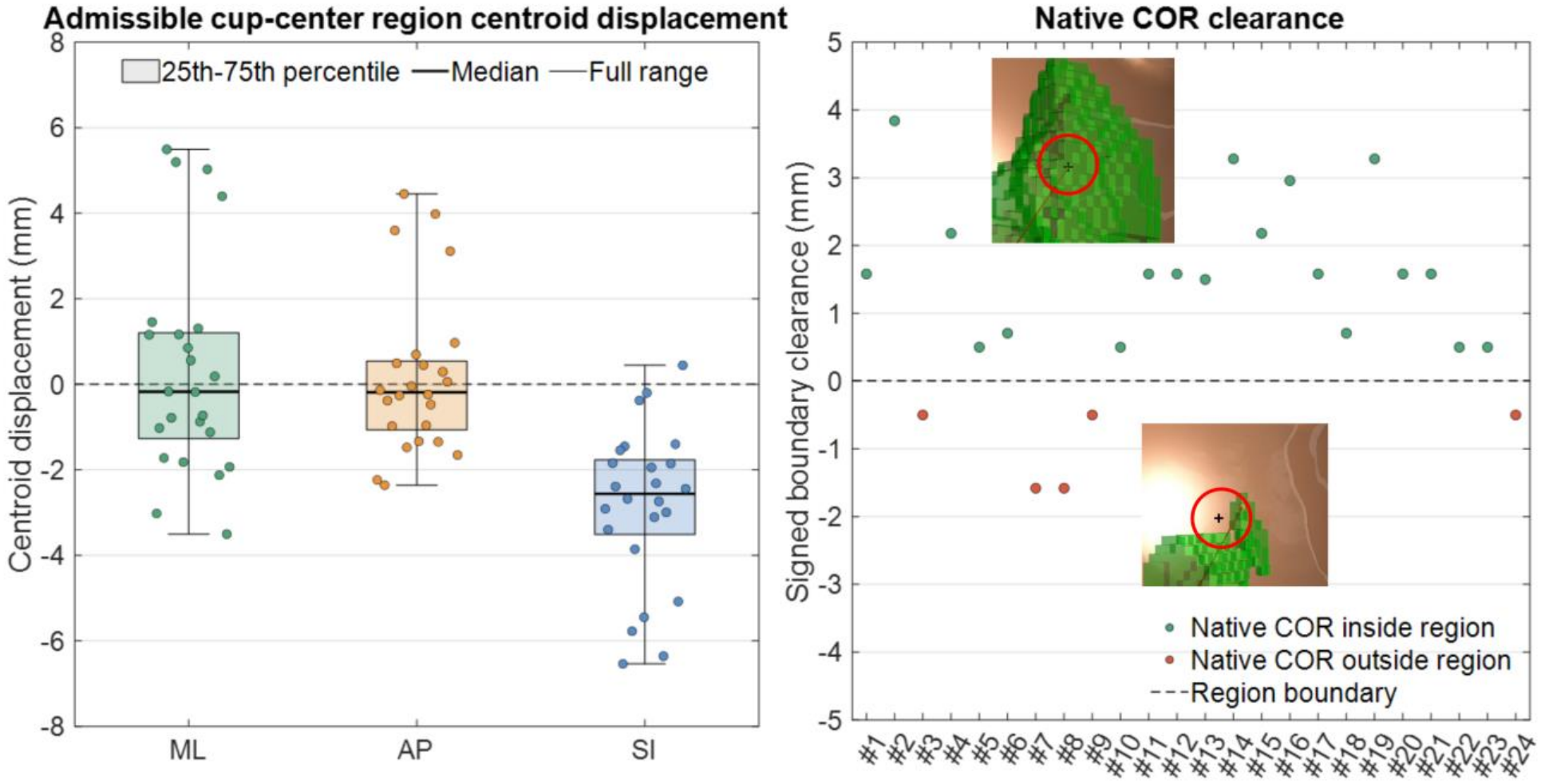
Supplemental initial wall-screened region summaries in 24 experimental hips. Left: signed region-centroid displacement from the native COR at the selected best-fit size. Positive ML, AP, and SI indicate lateral, anterior, and superior displacement. Right: signed native-COR distance to the voxel boundary, positive inside and negative outside.

